# Computational modelling reveals differential engagement of arterial wall constituents between different *ex vivo* biomechanical testing setups

**DOI:** 10.64898/2026.12.10.772928

**Authors:** Alessandro Giudici, Cédric H.G. Neutel, Koen W.F. van der Laan, Callan D. Wesley, Margarita G. Pencheva, Casper G. Schalkwijk, Tammo Delhaas, Pieter-Jan Guns, Koen D. Reesink, Bart Spronck

## Abstract

Arterial stiffness is a fundamental marker of vascular ageing. *Ex vivo* testing more thoroughly characterises the non-linear, anisotropic, viscoelastic biomechanics of arteries than *in vivo* stiffness measurements. However, differing loading conditions between testing setups often lead to contradictory experimental findings. We recently observed this in a head-to-head comparison between an oscillatory wire myograph (ROTSAC) and a physiologically motivated biaxial tester (DynamX). Here, we use constitutive modelling to explain differences in murine aortic biomechanics as assessed by the two setups. Using constituent-based quasi-linear viscoelastic (cbQLV) modelling, we simulated how aortas respond to ROTSAC- (uniaxial) and DynamX-like (biaxial) loading conditions, capturing both passive and active mechanics. Our cbQLV model also provided insight into the differential loading of elastin, collagen and vascular smooth muscle cells (VSMCs) by the two setups. In passive conditions, our model predicted higher collagen engagement with biaxial than uniaxial loading, explaining the more pronounced non-linear behaviours measured with DynamX than ROTSAC. Furthermore, collagen unloading upon VSMC contraction was larger in DynamX compared to ROTSAC, resulting in opposite contraction-induced stiffness changes at mean physiological pressures. Overall, this study underscores that the choice of testing setup directly impacts experimental observations and highlights constitutive modelling’s value for interpreting incongruencies between experimental studies.

## Introduction

The biomechanical properties of arteries, often assessed in terms of arteries stiffness, play a central role in cardiovascular disease. The stiffening of central arteries increases cardiac afterload and reduces the central-to-peripheral arterial stiffness gradient, thereby augmenting the transmission of pressure pulsatility to the peripheral circulation. Structural stiffness metrices, such as pulse wave velocity, distensibility, and compliance, allow for measuring arterial stiffness *in vivo* (2-4), offering valuable tools for monitoring vascular ageing in clinical settings. However, they only provide a snapshot of arterial function at the specific haemodynamic (i.e., loading) condition at the time of measurement (e.g., often at rest). Because the biomechanical behaviour of arteries is highly non-linear, anisotropic, and viscoelastic (5-7), these measurements are likely unrepresentative of the artery behaviour under different loading conditions (e.g., exercise). Furthermore, structural stiffness metrics reflect a combination of material (e.g., tissue composition and microstructure) and geometrical properties (e.g., wall thickness) (8), which complicates underpinning the exact mechanisms that underlie arterial stiffening and, more generally, vascular ageing. These limitations provide the rationale for developing techniques to measure the biomechanics of arteries under more controlled (loading) conditions *ex vivo* for the purpose of cardiovascular research.

A wide variety of experimental techniques have been used to study arterial biomechanics *ex vivo*. These methods differ both in complexity and in how closely they mimic physiological loading. Examples range from simple approaches, such as planar uniaxial tensile testing (9-11) and ring testing or wire myography (12, 13), to increasingly realistic setups, including bulge inflation (14), pressure myography (15), planar biaxial testing (16, 17), and physiologically motivated biaxial inflation-extension testing (18, 19). While they all provide a means to characterise the biomechanics of the tested artery, each technique does so by loading the artery in a different way, which may hinder the comparison of findings from different studies. For example, by using a tri-layered computational model of the aortic wall, we previously demonstrated that circumferential uniaxial testing loads the adventitia to a much lesser extent than a physiology-mimicking biaxial inflation-extension (10, 20). More recently, we performed a study in which we directly compared two experimental setups—namely the dynamic biaxial setup DynamX and the dynamic wire myograph ROTSAC—in their assessment of the biomechanical response of murine descending thoracic aortas (1). We also evaluated the sensitivity of both setups to detect and characterise age-related arterial stiffening, demonstrating significant inter-setup differences in arterial diameters, stiffness, and response to vasoconstrictors despite having maximised the similarity between testing protocols.

In the present manuscript, we aim to use constitutive modelling to provide a mechanistic explanation of the differences observed in our head-to-head comparison of the two experimental setups (1). By doing so, we also demonstrate the usefulness of our approach for determining whether discording observations between experimental studies may be explained by differences in mechanical testing techniques. We applied our constituent-based quasi-linear viscoelastic (cbQLV) model to show how the loading conditions of the two setups differentially engage the main load bearing constituents of arterial wall (including elastin, collagen and vascular smooth muscle cells (VSMCs)), which leads to (partially) inconsistent experimental observations.

## Methods

### Constitutive modelling framework

The wall of the murine descending thoracic aorta was assumed to be a thin-walled incompressible cylinder, and its viscoelastic mechanical behaviour was modelled using our cbQLV modelling framework (21), modified to also include the active contribution of VSMCs as described in previous work (22). Briefly, the elastic response of the wall tissue was modelled as the superposition of a passive contribution of the extracellular matrix (ECM) and an active contribution of VSMCs, leading to the following strain energy function

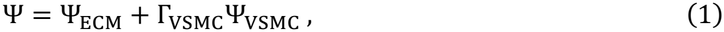

where Ψ_ECM_ and Ψ_VSMC_ describe the strain energy functions of the ECM and VSMCs, respectively, and 0 ≤ Γ_VSMC_ ≤ 1 is a VSMC activation coefficient which describes the level of VSMC contraction. Here, Γ_VSMC_ was set to either 0 or 1 to capture the vessel response in the fully relaxed (passive) and maximally contracted states (active), respectively, which implies that the passive contribution of VSMCs to arterial mechanics was assumed to be negligible. The ECM strain energy function Ψ_ECM_ was further decomposed in the summed contributions of an isotropic elastin matrix reinforced by four families of collagen fibres:

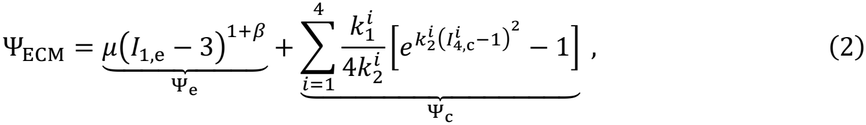

where Ψ_e_ and Ψ_c_ are the elastin and collagen parts of Ψ_ECM_, *µ* is an elastin stiffness-like parameter, *I*_1,e_ is the first invariant of elastin’s right Cauchy-Green tensor 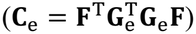, *β* = 0.15 is a “non-neo-Hookeanness” coefficient controlling the functional form of Ψ_e_, 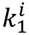 and 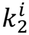 are a stiffness-like and a non-linearity parameter for the *i*-th collagen fibre family, respectively, and 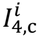 is the fourth invariant of the right Cauchy-Green tensor of the *i*-th collagen fibre family 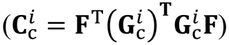. The deformation gradient 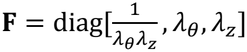 defines the deformation of the artery from an *in vivo* reference configuration *κ*_ref_, here defined as geometrical configuration of the artery when stretch to its *in vivo*-like axial stretch and pressurised to 100 mmHg (*λ*_*θ*_ and *λ*_*z*_ denote the circumferential and axial component of **F**, whilst the radial component is determined from the incompressibility constraint). **G**_e_ is the elastin deposition stretch matrix describing elastin’s predeformed state in *κ*_ref_, defined as:

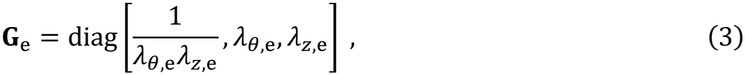

where *λ*_θ,e_ and *λ*_z,e_ are elastin’s deposition stretches in the circumferential and axial directions, respectively. Similarly, 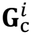 is the deposition stretch matrix of the *i*-th collagen fibre family

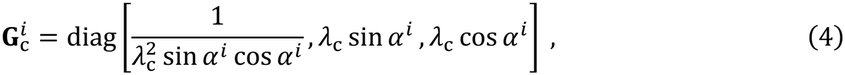

where *λ*_c_ is the collagen fiber deposition stretch in the fiber direction, and *α*^*i*^ is the *i*-th collagen fiber family’s orientation angle in the circumferential-axial plane. *α*^1^ = 0°, *α*^2^ = 90°, and *α*^3,4^ = ±*α* denote axially, circumferentially, and diagonally oriented fibres, respectively.

Because of the structural arrangement of their contractile apparatus, the active contribution of VSMCs is length-dependent and can be captured well with a gaussian function of the vessel deformation (23). This means that there exists an optimal deformation level at which VSMCs produce their maximum “force” and that the generated force slowly drops as the deformation deviates from this optimal level. Because VSMCs are thought to act predominantly in the circumferential direction, Rachev and Hayashi described the VSMC-generated circumferential stress with a gaussian-like function of the vessel circumferential stretch (24). However, applying this model to our experimental data demonstrated that a purely circumferential contribution fails to accurately capture the biaxial VSMC behaviour (25). We, therefore, propose a revised version of Rachev and Hayashi’s model that accounts for the in plane orientation dispersion of VSMCs

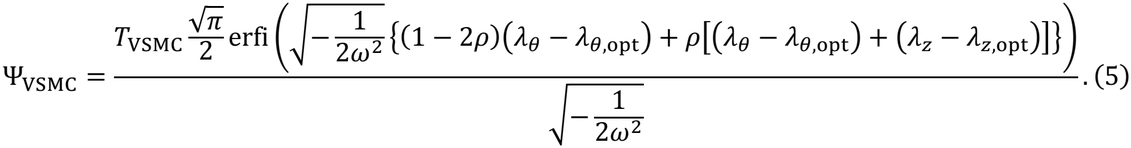

where *λ*_*θ*,opt_ and *λ*_*z*,opt_ are the optimal circumferential and axial stretches, respectively, at which VSMC produce their maximum force, *T*_VSMC_ is a stress-like parameter determining the peak stress generated by VSMCs, *ρ* is a dispersion parameter which determines the in-plane anisotropy of the VSMC contribution (i.e., with *ρ* = 0, VSMC contribute to the wall behaviour only circumferentially and, with *ρ* = 0.5, VSMC provide the same contribution in the circumferential and axial direction), *ω* controls the width of the gaussian stress function resulting from Eq. 5, and *erfi* indicates the Gauss error function.

Given Eqs. 1–5, the 2^nd^ Piola-Kirchhoff (2^nd^ PK) stresses in the three principal directions (i.e., circumferential *θ*, axial *z*, and radial *r*) can be calculated as

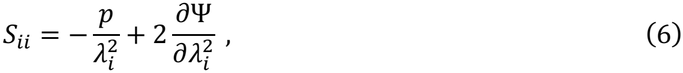

where *p* is a Lagrange multiplier enforcing incompressibility (expressions of *S*_*ii*_ for the VSMC part of Ψ are provided in the Appendix).

The viscoelastic behaviour of elastin, collagen, and VSMCs is governed by three reduced relaxation functions of the type

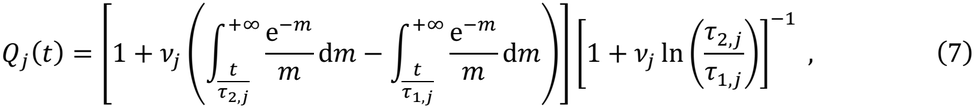

where *j* ∈ {e, c, VSMC} (e = elastin, c = collagen, VSMC=vascular smooth muscle cell), and *ν*_*j*_, *τ*_1,*j*_, and *τ*_2,*j*_ are the viscous gain and relaxation time constants of constituent *j*. Given Eq. 6, the viscoelastic Cauchy stress at any time *t* can be calculated as

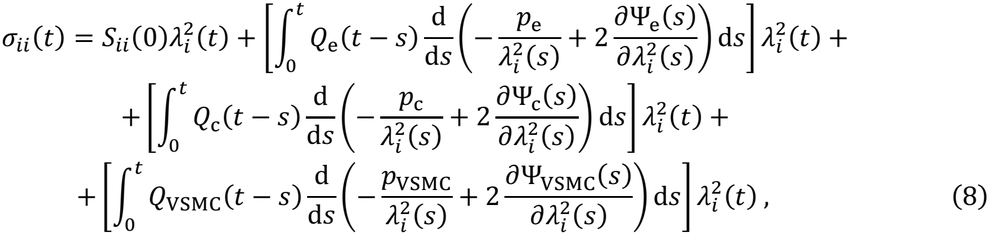

where *p*_e_, *p*_c_, and *p*_VSMC_ are Lagrange multipliers enforcing incompressibility for the elastin-, collagen- , and VSMC-borne part of the wall stress, respectively, and *S*_*ii*_ (0) is the 2^nd^ PK stress at *t* = 0 (21).

### Simulation of the experimental conditions in the biomechanical testing setups

**Figure 1** provides a graphical overview of the biomechanical simulations performed in this study. In previous work from our group (22), we used our DynamX biaxial testing setup to characterise murine aortic ageing by comparing the passive biomechanics and contractile capabilities of thoracic aortas of *n*=5 5-month-old and *n*=5 24-month-old mice (**Figure 1A**). In that study, we used our cbQLV model (see Section: *Constitutive modelling framework*), mouse-specifically parameterised on DynamX data (**Figure 1B**), to tease out key differences in viscoelastic biomechanical properties between the two age groups. In the present study, we exploit these mouse-specifically parameterised models to simulate the loading of the mouse descending thoracic aorta in both the DynamX (**Figure 1C**) and ROTSAC (**Figure 1D**) setups. The results of these simulations were then used to provide mechanistic explanation of the differences observed in our head-to-head comparison study (1). All simulations were performed in MATLAB (version 2025a, The MathWorks, Natick, MA, USA). A detailed description of the DynamX experimental protocol and cbQLV parameter estimation can be found in our previous works (21, 22). The constitutive model parameters and reference configuration geometrical parameters of all ten mouse aortas are also reported in the **Supplementary material, Table S1** of the present study. The Supplementary material also provides an example of the ability of our cbQLV model to capture well the complex, non-linear biaxial behaviour of the murine thoracic aorta (**Figure S1**).

**Figure 1.**
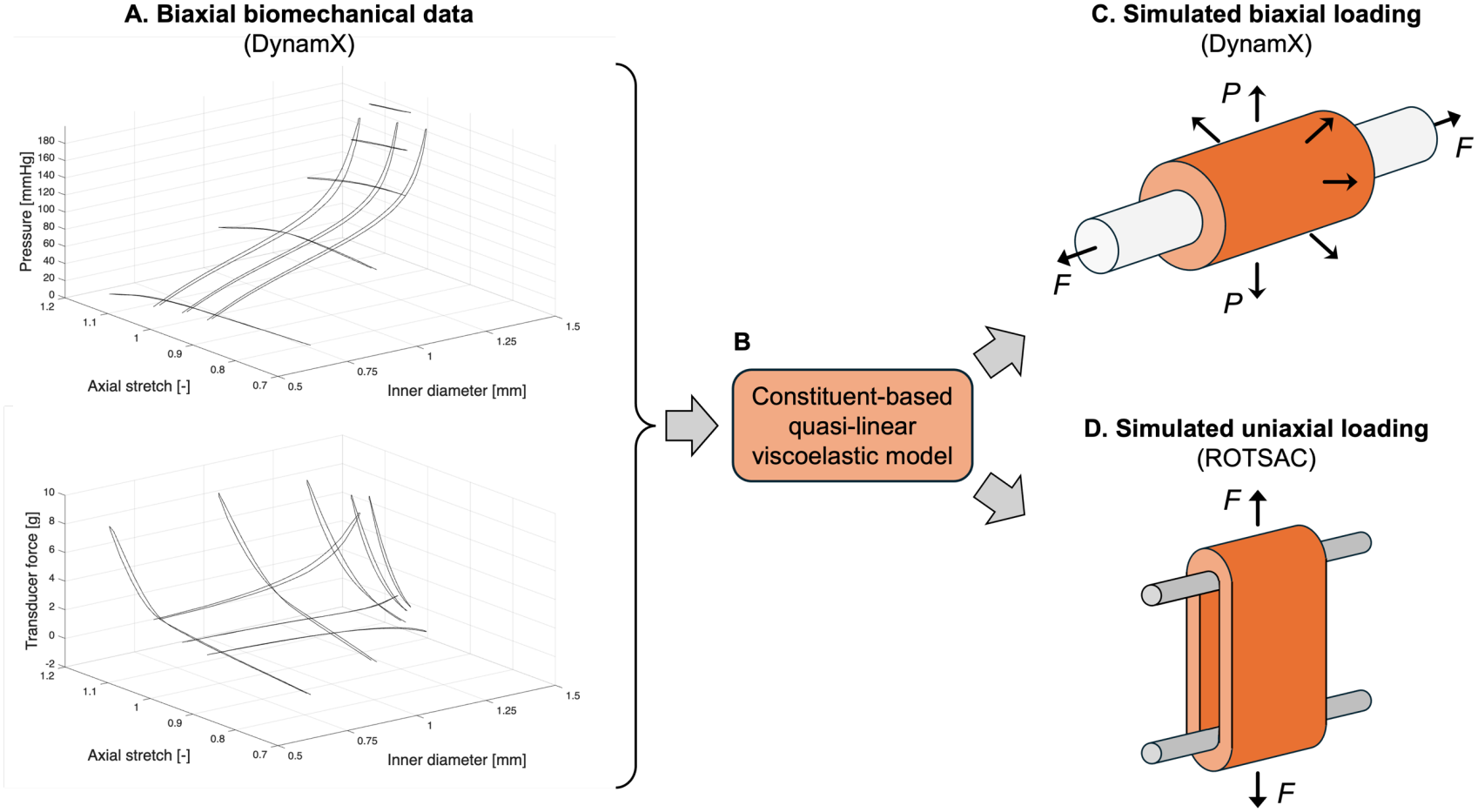
Graphical overview of the computational modelling simulations performed in this study. Biaxial biomechanical data of murine descending thoracic aortas measured with the DynamX setup (Panel A) were used to parameterise our constituent-based quasi-linear viscoelastic model (Panel B). The parametrised models were then used to simulate the loading conditions generated by two setups: biaxial (DynamX, Panel C) and uniaxial (ROTSAC, Panel D). *F*: force; *P*: pressure.

#### DynamX simulations

DynamX is an advanced pressure myograph that allows performing physiologically relevant biaxial biomechanical testing of arteries (**Figure 1C**). The setup subjects arterial segments to controlled (dynamic) pressurisation and axial elongation, while measuring the resulting outer diameter and axial force. Here, we used the parameterised model (22) to replicate the experimental conditions described in our setup comparison study (1), particularly simulating two biomechanical tests: 1) quasi-static inflation (3 mmHg/s) of the aorta between 0 and 200 mmHg, and 2) dynamic, sinusoidal pressurisations of the aorta, with a frequency of 10 Hz, an amplitude of 20 mmHg, and at mean pressures of 70, 90, 110, 130, 150, and 170 mmHg. In both scenarios, the axial stretch of the aorta was kept constant at its *in vivo*-like level, which was determined experimentally as the axial stretch at which the transducer axial force (sometimes termed “reduced axial force”) remains relatively constant over a wide (10–180 mmHg) pressure range (26). Additionally, each biomechanical test was simulated under two VSMC contractile conditions: 1) fully relaxed (i.e., passive behaviour, *H*_VSMC_ = 0), and 2) maximally contracted (i.e., *H*_VSMC_ = 1). Henceforth, this leads to a total of four simulated scenarios.

Based on the Cauchy stress as defined in Eq. 8, the luminal pressure and reduced axial force can be calculated as

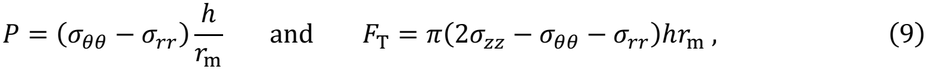

where *h* = *H*/*λ*_*θ*_*λ*_*z*_ is the vessel’s wall thickness under load (i.e., axially stretched and pressurized), and *r*_m_ = *R*_m_*λ*_*θ*_ is the corresponding mid-wall radius. *H* and *R*_m_ are the artery thickness and mid-wall radius in the *in vivo* reference configuration. To replicate the experimental conditions, the simulations were run by imposing pressure–time and axial stretch–time relationships as inputs, which implied iteratively identifying at each time point the circumferential stretch *λ*_*θ*_ that minimises the cost function

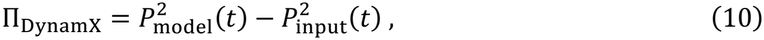

where *P*_model_(*t*) and *P*_input_(*t*) are the modelled and imposed pressure at time *t*, respectively. *P*_model_(*t*) can be determined using Eqs. 8 and 9 provided that the deformation history for time ranging 0–*t* is known.

#### ROTSAC simulations

The ROTSAC is a specialised wire myograph that allows for dynamically stretching an arterial ring at physiologically relevant loading rates (**Figure 1D**). For a single-layered (i.e., radially uniform), thin-walled arterial model, the loading condition applied by the ROTSAC system can be approximated with that of a uniaxial tensile test in the circumferential direction. Because of the arterial wall incompressibility, elongating the sample in one direction (e.g., circumferentially) results in the sample shrinking in size in both the other two orthogonal directions (i.e., axially and radially) which are traction free (i.e., no load is applied in these directions). Wire myographs apply a circumferential deformation and measure the resulting force exerted by the ring on the wires, which is converted into pressure through the Laplace equation (Eq. 9, left) to apply loading conditions that are more relevant to arterial physiology, as described previously (1). This conversion to pressure also allowed us to perform a one-to-one comparison between experimental setups, by imposing identical pressurisation conditions in the two setups. As such, also for the ROTSAC, we simulated 1) a 0-to-200 mmHg quasi-static “pressurisation”, and 2) dynamic, sinusoidal “pressurisations”, with a frequency of 10 Hz, an amplitude of 20 mmHg, and at mean pressures of 70, 90, 110, 130, 150, and 170 mmHg. As for DynamX, simulations were performed for both maximally relaxed and fully contracted VSMC states.

Unlike in the biaxial simulations described above, the only simulation input of the ROTSAC experiments is the imposed pressure–time relationship. The entire deformation state (i.e., both *λ*_*θ*_ and *λ*_*z*_) must be determined iteratively for each timepoint to match the imposed pressure while simultaneously fulfilling the traction-free boundary condition in both the axial and radial directions, i.e., minimising the cost function

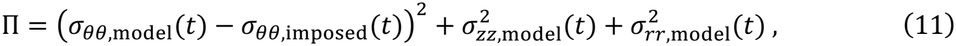

where *σ*_*θθ*,model_(*t*), *σ*_*zz*,model_(*t*) and *σ*_*rr*,model_(*t*) are the modelled circumferential, axial and radial Cauchy stresses, respectively, and *σ*_*θθ*,imposed_(*t*) is the imposed circumferential Cauchy stress. Notably, Eq. 11 implicitly assumes *σ*_*zz*,imposed_(*t*) = 0 and *σ*_*rr*,imposed_(*t*) = 0 due to the traction-free condition. *σ*_*θθ*,imposed_(*t*) can be determined from the imposed pressure *P via* the Laplace equation (Eq. 9).

### Biomechanical variables

The objective of this work is to provide a constitutive model interpretation of key findings from our setup comparison study (1). Because the cbQLV model parameterisation was based only on DynamX data and simulating ROTSAC-like uniaxial loading conditions requires considerable extrapolation beyond the deformation range explored with the DynamX (**Supplementary material, Figure SX**), our first step was to validate the ROTSAC simulations against the experimental measurements. To this end, we calculated the same biomechanical parameters that we reported in our experimental study. From the simulated dynamic pressure–diameter relationships, we determined the inner diameter at “end diastole” (the minimum of the sine wave) and the structural stiffness of the artery, which describes the stiffness of the artery as a solid structure (i.e., accounting for both the mechanical properties of the tissue material and the geometrical feature of the artery). The structural stiffness was calculated as diastolic-to-systolic Peterson’s modulus of elasticity:

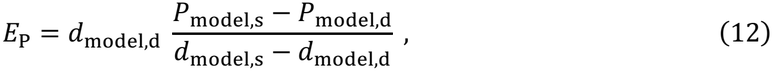

where *d*_model,s_ and *d*_model,d_ are the modelled systolic and diastolic inner diameters, respectively, and *P*_model,s_ and *P*_model,d_ are the modelled systolic and diastolic pressures, respectively. The inner diameter of the vessel can be determined from the deformation state as

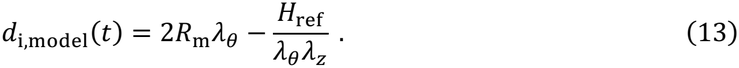

For any given dynamic pressure range, the effect of VSMC contraction on arterial structural stiffness was evaluated by calculating the ratio between *E*_P_ in maximally contracted and fully relaxed conditions.

As a second step, we used our constitutive model to evaluate inter-setup differences in material biomechanical variables, which characterise the intrinsic properties of aortic wall tissue independently from the geometrical properties (e.g., wall thickness and radius). For each simulated dynamic pressure–diameter relationship, circumferential and axial stresses were evaluated as averages over the entire relationship. The material stiffness of the wall tissue was quantified as incremental elastic modulus, calculated as the slope of the linear regression of circumferential stress–circumferential stretch relationships. Finally, we evaluated whether inter-setup differences in biomechanical variables at any given pressurisation condition could be explained by how ROTSAC and DynamX differentially engaged elastin, collagen and VSMCs. Constituent-specific circumferential load bearing was determined as

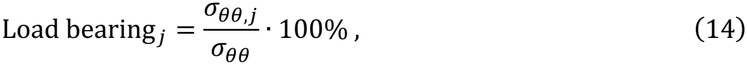

where *σ* _*θθ,j*_ is the contribution to the total stress given by constituent *j* = {e, c, VSMCs}, as shown in Eq. 8 (27).

### Statistical analysis

As per study design, we evaluated the biomechanical properties of arteries along three main axes: 1) ROTSAC vs DynamX (i.e., setup effect), 2) adult vs old mice (i.e., ageing effect), and 3) between different pressure loading conditions (i.e., pressure effect). For each investigated biomechanical variable, we evaluated the significance of these three effects and their interactions through a 3-way repeated-measure analysis of variance (ANOVA, repeated measures for the pressure and setup effects), followed by Holm-Šídák post-hoc tests for differences between specific subgroups. Statistical analyses were performed in Prism 10 (Version 10.4.1, GraphPad Software, Boston, MA, USA). Data are presented as mean ± standard error. *p*<0.05 was considered statistically significant.

## Results

### Validation of the ROTSAC simulations

**Figure 2A** and **2C** compare model-predicted changes in diameter and structural stiffness with increasing pressure under simulated ROTSAC-like loading with those measured experimentally with the ROTSAC setup (1). **Figure 2B** and **D** display the corresponding relationships for the simulated DynamX-like loading condition. The simulated diameter–pressure relationship for ROTSAC-like loading closely matched the one measured experimentally (**Figure 2A**), also showing a markedly lower degree of non-linearity compared to the DynamX-like biaxial loading (**Figure 2A** vs **B**, *p*<0.001 for the pressure × setup interaction term). As a result, while simulated diastolic diameters did not differ between the two setups at 50 mmHg, they were significantly higher in the DynamX in the mid-to-high pressure range (≥70 mmHg for adult mice, 90–110 mmHg for aged mice, *p*<0.05), which agrees with our previous experimental observations (1). Notably, however, the ROTSAC experiments evidenced a significant difference in aortic diameter between aged and adult mice which was not predicted by our cbQLV model (**Figure 2A**).

**Figure 2.**
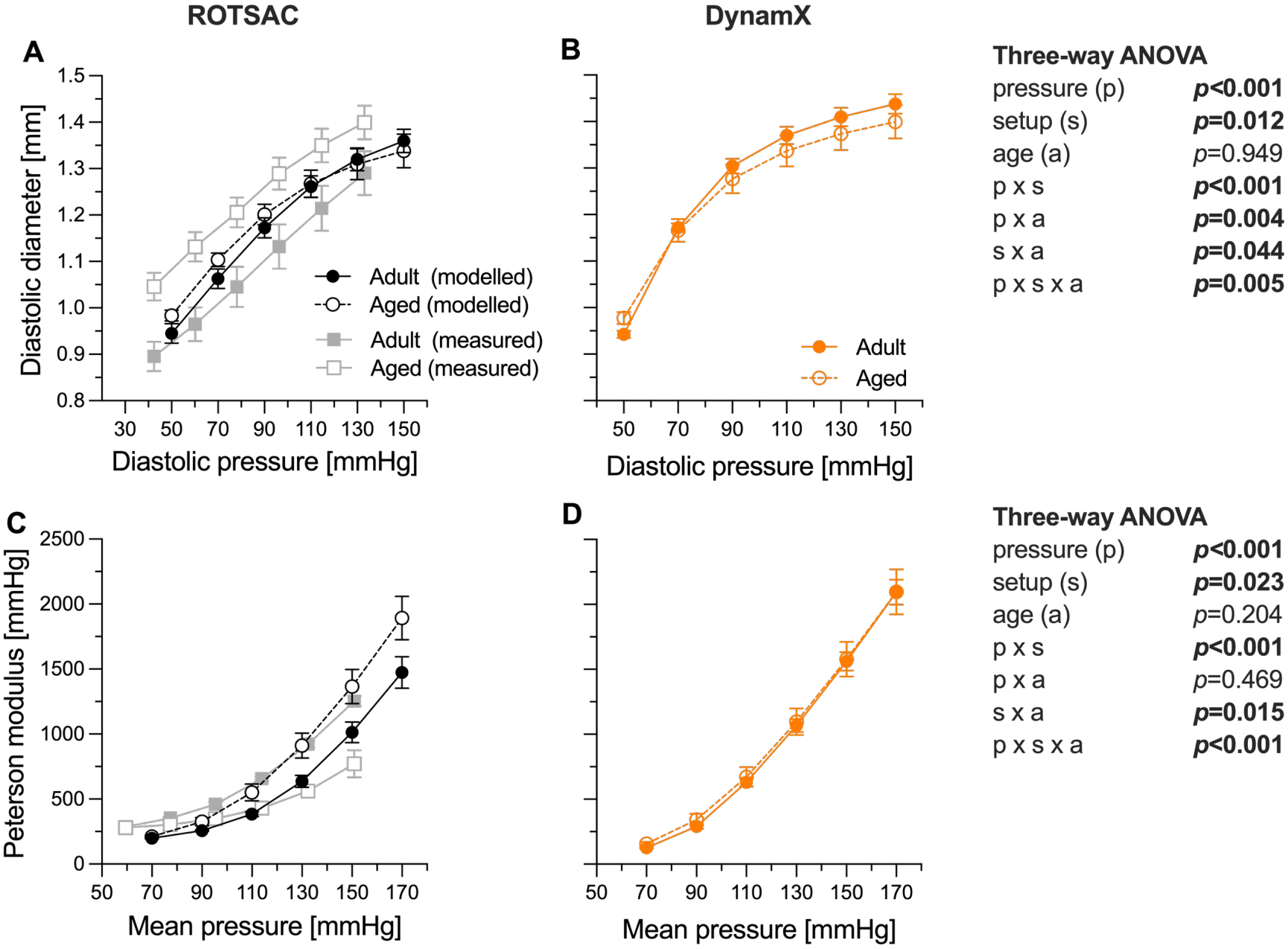
Comparison of murine descending thoracic aortic diameter and structural stiffness between ROTSAC- and DynamX-like simulated loading in passive contractile conditions. Panels A and C: diameter and structural stiffness (as Peterson modulus) for the ROTSAC-like loading condition. Panels B and D: diameter and structural stiffness (as Peterson modulus) for the DynamX-like loading condition. Because the constituent-based quasi-linear viscoelastic model was parameterised on DynamX data alone, Panels A and C also compare the simulated response to ROTSAC-like loading with that measured experimentally in our previous head-to-head comparison between experimental setups (1). Note that, in that study, the diameter of the hooks onto which aortic segments were mounted in the ROTSAC (see Figure 1D) were not taken into account when converting the measured force into an equivalent pressure. This led to an overestimation of the true equivalent pressures. The hook dimensions are accounted for in this graph, which explains the leftward shift of the measured datapoints in Panels A and C.

The cbQLV model predicted well the structural stiffening of the murine aorta with pressure under ROTSAC-like uniaxial loading (**Figure 2C**), including the significant differences in structural stiffness between aged and adult mice at high pressures (>100 mmHg). Furthermore, in agreement with experimental observations (1), the pressure–*E*_p_ relationship was steeper in the DynamX than in the ROTSAC, especially in adult mice (*p*<0.001 for both pressure × setup interaction term and pressure × setup × age interactions). Indeed, *E*_p_ was lower in the DynamX simulations than in the ROTSAC simulations at 70 mmHg (Adult: 126±6 vs 199±3 mmHg, *p*=0.043; Aged: 157±14 vs 212±9 mmHg, *p*=0.388), but higher in the DynamX than in the ROTSAC at 170 mmHg (Adult: 2095±97 vs 1474±121 mmHg, *p*=0.025; Aged: 2096±173 vs 1892±167 mmHg, *p*=0.988).

### Model-based evaluation of differences in tissue-level biomechanics between loading conditions

#### Passive Biomechanics

Simulated DynamX-like loading led to significantly higher circumferential stresses (except in aged mice at 70 mmHg, **Figure 3A** and **B**) and material stiffnesses (except at 70 mmHg in adult mice and <110 mmHg in aged mice, **Figure 3C** and **D**) compared to simulated ROTSAC-like loading. Additionally, while these biomechanical variables were both significantly lower in aged compared to adult mice in DynamX simulations at pressures ≥110 and 130 mmHg, respectively (**Figure 3B** and **D**), they did not differ with age for ROTSAC-like loading (**Figure 3A** and **C**). Notably, axial stresses were, by definition, null in ROTSAC simulations due to the absence of axial loading (**Figure 3E** and **F**), whilst DynamX simulations led to a nearly equibiaxial stress condition.

**Figure 3.**
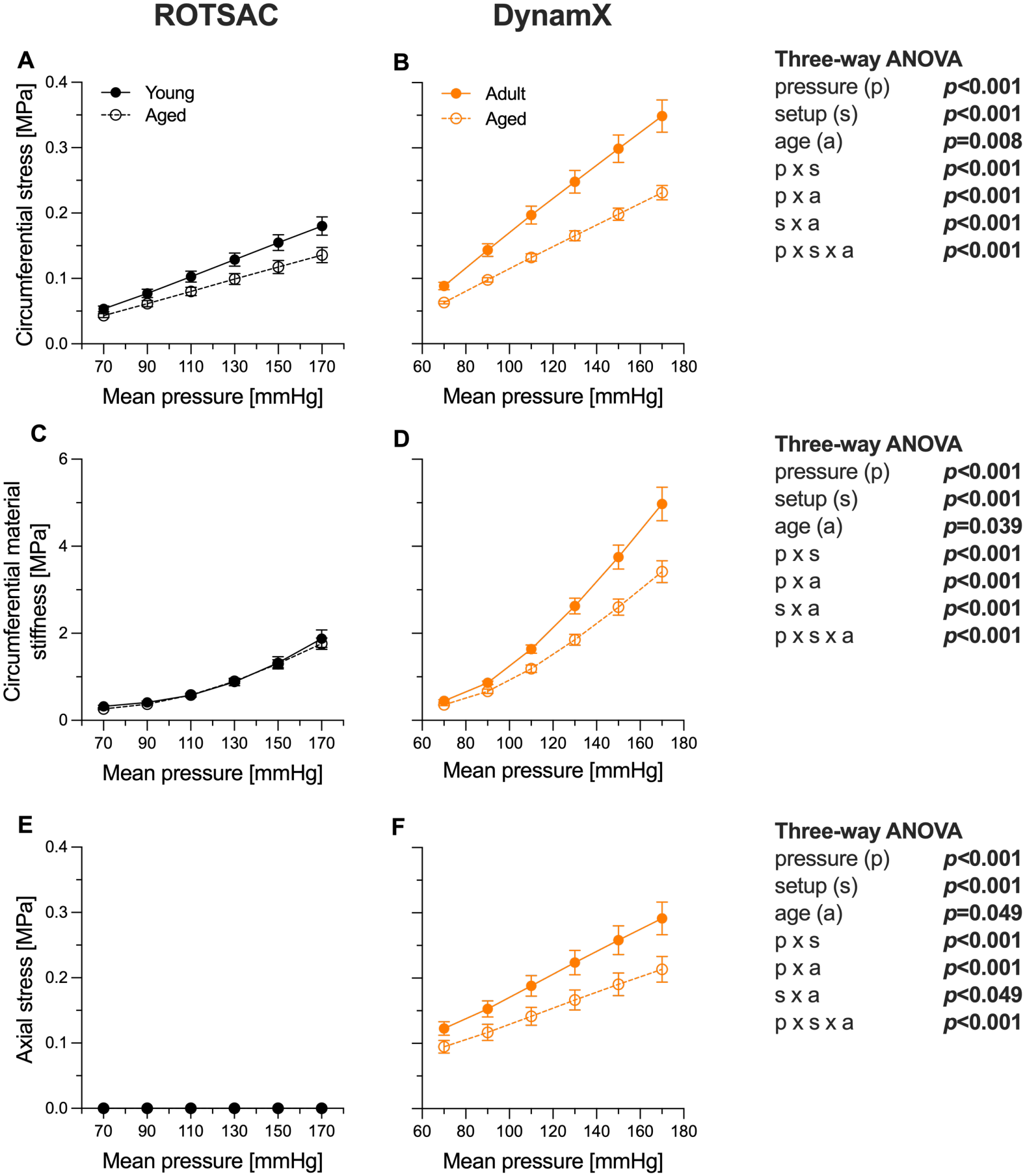
Comparison of material biomechanical variables of murine descending thoracic aortas between simulated ROTSAC- and DynamX-like loading in passive contractile conditions. Panels A, C, and E: Circumferential stress, circumferential material stiffness (i.e., incremental elastic modulus), and axial stress for a the ROTSAC loading condition. Panels B, D, and F: Circumferential stress, circumferential stiffness, and axial stress for the DynamX loading condition. Notably, in the ROTSAC simulation, the acting deformation field at each pressure was determined by imposing traction free boundary conditions (lack of external loading) in both the axial and radial directions, leading to null axial stress as shown in Panel E.

According to our simulations, the two setups differentially engaged arterial wall constituents (*p*<0.001, **Figure 4**), with the ROTSAC yielding a higher relative engagement of elastin across the entire pressure range in both adult and aged mice (*p*<0.01 for all comparisons in both groups). Notably, in the ROTSAC, elastin’s load bearing at low pressures (70–90 mmHg) exceeded 100% due to collagen fibres working under compression in this range (i.e., yielding a negative load bearing). Once more, our analysis indicated a significant setup × age interaction effect (*p*=0.005); while no differences were found between aged and adult mice, aged mice tended to show lower elastin load bearing (∼12–13% difference) than adult mice in the ROTSAC, which was less noticeable in the DynamX (**Figure 4A** vs **B**).

**Figure 4.**
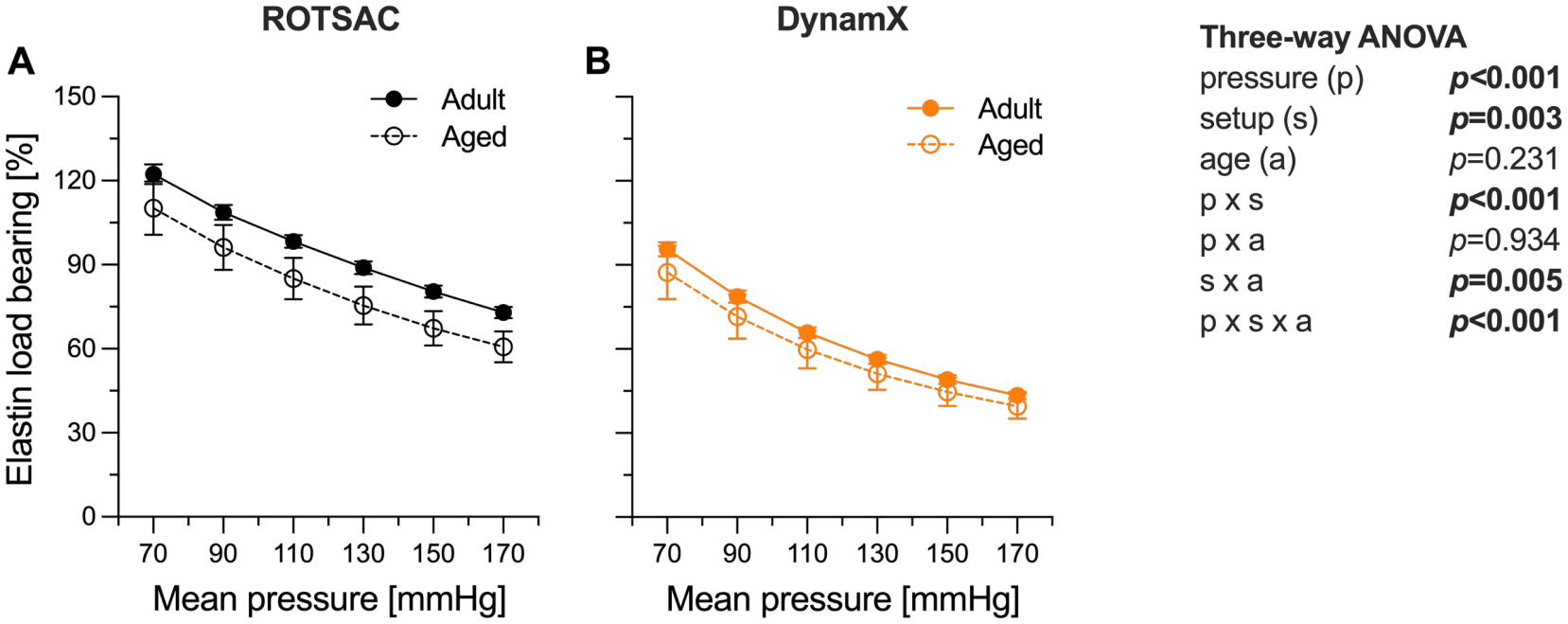
Comparison of constituent-specific load bearing between simulated ROTSAC- and DynamX-like loading in passive contractile conditions. Panel A: Elastin load bearing as a function of pressure in adult and aged mice for a the ROTSAC loading condition. Panel B: Elastin load bearing as a function of pressure in adult and aged mice for the DynamX loading condition. Notably, due to the absence of vascular smooth muscle cell contraction, collagen loadbearing can be calculated as 100% − elastin load bearing.

#### Active biomechanics

In both simulated scenarios, VSMC contraction affected both the structural and material stiffness of the arterial wall (**Figure 5**), generally causing stiffening at low pressures and softening at high pressures (*p*<0.001 for pressure effect). The pressure at which this transition occurred tended to be higher in simulations of ROTSAC-like loading (∼130 mmHg, **Figure 5A** and **C**) than in those of DynamX-like loading (∼100 mmHg in adult and ∼120 mmHg in aged mice, **Figure 5B** and **D**, respectively), with a statistically significant pressure × setup interaction for structural stiffness but not for material stiffness. Furthermore, age also modified the relationship between VSMC-mediated stiffness modulation and pressure, with young mice generally exhibiting higher stiffening and softening than aged ones (*p*<0.05 for both stiffness metrics).

**Figure 5.**
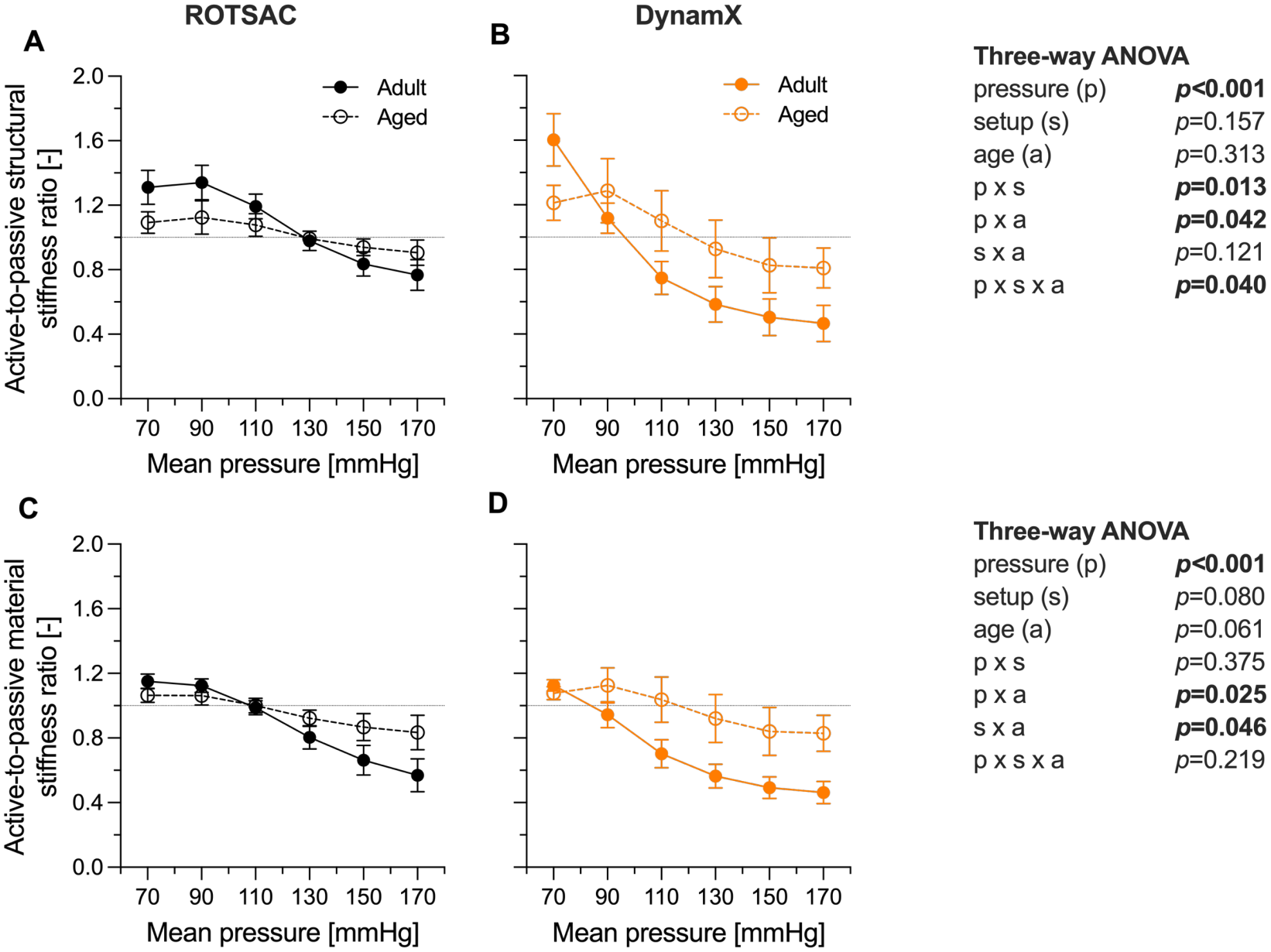
Comparison of the vascular smooth muscle cell (VSMC)-mediated structural (as Peterson modulus) and material (as circumferential incremental elastic modulus) stiffness modulation between simulated ROTSAC- and DynamX-like loading conditions. Panel A and B: Active-to-passive structural stiffness ratio as a function of pressure in adult and aged mice for the ROTSAC and DynamX loading conditions, respectively. Panel C and D: Active-to-passive material stiffness ratio as a function of pressure in adult and aged mice for the ROTSAC and DynamX loading conditions, respectively.

In both setups, VSMC contraction unloaded both elastin and collagen (**Figure 6**). The degree of unloading depended on the acting pressure level (*p*<0.001 for both elastin and collagen), with this relationship being modulated both by age (*p*=0.042 and 0.003 for elastin and collagen, respectively) and by the setup (*p*=0.013 and 0.007 for elastin and collagen, respectively). Additionally, while the load bearing shift from elastin to VSMC tended to decrease with pressure (no significant pairwise differences for all subgroups), that from collagen to VSMC followed the opposite trend (significant pairwise differences only in adult mice in DynamX simulations). Furthermore, VSMC contraction differentially unloaded collagen in the two setups (*p*=0.029), especially in adult mice where collagen unloading was significantly higher in DynamX than in ROTSAC for pressures above 110 mmHg (**Figure 6C** vs **6D**).

**Figure 6.**
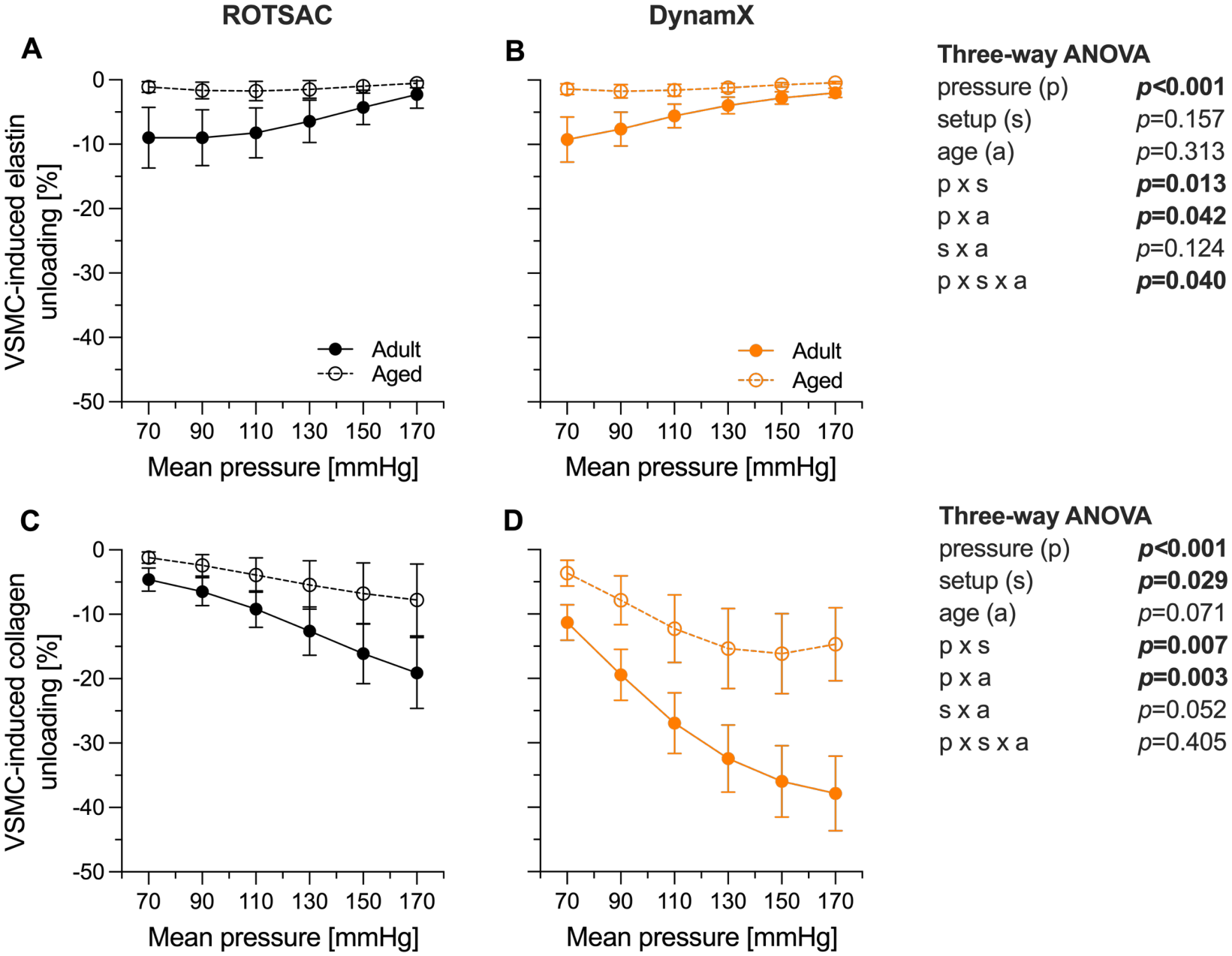
Comparison of the vascular smooth muscle cell (VSMC)-mediated unloading of elastin and collagen fibres between simulated ROTSAC- and DynamX-like loading conditions. Panel A and B: VSMC-mediated elastin unloading for ROTSAC- and DynamX-like loading, respectively. Panel B: VSMC-mediated collagen unloading for ROTSAC- and DynamX-like loading, respectively.

## Discussion

In the present study, we used our cbQLV model to simulate the response of the mouse thoracic aorta to the loading conditions imposed by two setups: a physiologically motivated biaxial tester, DynamX, and an oscillatory wire myograph, ROTSAC. With these simulations, we aimed to provide a microstructural interpretation of the experimental observations of our previous study, where we showed that the choice of the testing setup for characterising the dynamic mechanical properties of arteries (i.e., DynamX vs. ROTSAC) may significantly impact the results (1). Specifically, when comparing the biomechanics of the thoracic aorta of adult and aged mice, we found that the setup 1) determined whether significant differences in passive biomechanical properties between age groups were identified, and 2) led to differences in how VSMC contraction modulates arterial stiffness. Although only DynamX biomechanical experimental data were used to parameterise our cbQLV model, simulations of ROTSAC-like loading conditions agreed well with ROTSAC experimental data, demonstrating the ability of the model to extrapolate the biomechanical response of the murine aorta beyond the measured range. Our computational analysis suggested that inter-setup differences in results predominantly stem from the differential loading of wall constituents (elastin and collagen) induced by the two experimental settings.

### Reduced collagen engagement under uniaxial compared physiological biaxial loading

The loading conditions imposed by biaxial testing setups, such as DynamX, are very different from those imposed by wire myographs, such as ROTSAC. A biaxial tester loads (and stretches) the sample in two orthogonal directions, typically the axial and circumferential directions as these reproduce the loading of arteries *in vivo*, consisting of a constant elongation along the vessel main axis and a dynamic diameter expansion due to pressurisation (28). Conversely, a wire myograph loads an arterial ring in a single direction (i.e., circumferential), whilst the tissue is load- and constraint-free in the other two orthogonal directions (i.e., axial and radial) (10). This loading configuration results in the ring stretching circumferentially whilst shrinking in both other orthogonal directions (i.e., in thickness and width). Because of this important difference in deformation field between setups, it is reasonable to expect inter-setup differences in the engagement of arterial wall constituents. Particularly, it has long been known that arterial collagen is organised in bundles of fibres which 1) appear as wavy at sub-physiological deformations/pressures and increasingly straighten as the load increases (17, 29, 30), thereby signifying a load-dependent increase in load bearing, and 2) are oriented in a double symmetrical helix in the artery circumferential-axial plain (22, 31-33). Because of this diagonal orientation, the fibre deformation along its direction inherently depends on the acting deformation in both circumferential and axial directions of the vessel (as expressed by the 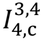 invariants in our model). As such, it is mechanically intuitive to expect collagen fibres to be stretched more and faster with pressurisation under a biaxial compared to a uniaxial loading configuration.

Our modelling confirmed this expectation. In the absence of VSMC contraction, the collagen load bearing was significantly higher for DynamX than for ROTSAC across the entire investigated pressure range (**Figure 4**), with collagen fibres even operating under compression at pressure below mean physiological pressures in the ROTSAC (note the elastin load bearing exceeding 100% at 70–90 mmHg in **Figure 4A**). Wall stresses also differed between the loading conditions. Circumferential and axial wall stresses were similar in the DynamX, which is consistent with the hypothesis that arterial remodelling aims to preserve tissue-level biomechanical homeostasis under physiological loading conditions (34). Conversely, not only the circumferential uniaxial loading imposed by ROTSAC implies null stress in the axial direction, but it also leads to consistently lower circumferential stresses (-35-45%) independently of the acting pressure. At the whole-artery level, the faster recruitment of collagen fibres imposed mechanistically explained why DynamX yielded more non-linear pressure–diameter curves and steeper structural stiffness–pressure relationships than ROTSAC, as observed both experimentally (1) and in our simulations (**Figure 2**).

### Ageing-induced arterial remodelling preserves aortic function under physiological loading conditions

Differences in collagen recruitment may also explain inter-setup incongruencies in the quantification of the effect of ageing on aortic mechanics. Both our experiments (1) and simulations indicated that aortas of aged mice tended to be structurally stiffer than those of adult mice under uniaxial loading (**Figure 2C**), whilst no differences were observed under physiologically relevant biaxial loading conditions in DynamX. Our model attributed this finding to potential differences in collagen mechanics between groups. Indeed, vascular ageing is associated with collagen deposition in the media (35). The elastin-rich media appeared to be particularly engaged in the unphysiological loading condition of a uniaxial test (higher elastin loadbearing in ROTSAC then DynamX, **Figure 4A** vs **B**). It is possible that this difference in collagen biomechanics becomes less relevant when the tissue is physiologically loaded. This observation would be consistent with arterial remodelling aiming to preserve “functional homeostasis” for the loading condition experienced *in vivo* (34), which is mimicked more closely by DynamX than ROTSAC.

Interestingly, material stiffness followed the opposite trend compared to structural stiffness: it differed between adult and aged mice in the DynamX but not in the ROTSAC (**Figure 3C** and **D**). This result is not surprising when considering that aged mice had a much thicker aorta than adult mice, likely due to hypertrophy of VSMCs (22). Indeed, structural stiffness reflects an interaction of both material stiffness and geometrical properties of a vessel. As such, arteries with similar structural stiffness but different wall thicknesses must differ in material stiffness (as seen in DynamX), whilst arteries with comparable material stiffness but different wall thickness must have different structural stiffness (as seen in ROTSAC). Once more, these contrasting observations underscore how experimental conditions may heavily influence the outcome of a study.

### Collagen engagement modulates the biomechanical response to VSMC contraction

As expected, VSMC contraction unloaded passive ECM wall constituents: i.e., collagen and elastin. However, because collagen load bearing was higher under biaxial compared to uniaxial loads, collagen unloading was larger in the DynamX than in the ROTSAC (**Figure 5**). This also affected the change in arterial stiffness induced by VSMC contraction. In both setups, at pressures where VSMC contraction predominantly unloaded elastin, arterial stiffness increased in response to VSMC contraction. In simple terms, this is because the mechanical response of contracted VSMCs is generally stiffer than that of elastin (36-38). Conversely, at pressures where VSMCs predominantly unloads collagen, VSMC contraction de-stiffens the artery wall. Because elastin dominates the biomechanical response of arteries to ROTSAC-like deformations (including at physiological pressures), de-stiffening due to VSMC contraction was only observed at high pressures. In contrast, in DynamX, the toe-region in the pressure–diameter relationship associated with collagen recruitment is in the physiological pressure range (5, 6). This fact explains why VSMC-induced arterial stiffening was only observed at sub/low-physiological pressures. Our simulations, therefore, explain why, in the experiments, the two setups showed opposite contraction-induced changes in aortic stiffness at a mean pressure of 90 mmHg (see Figure 4b and d in (1)).

Nonetheless, it is worth considering that the different loading conditions in the two setups may also have directly affected the VSMC behaviour measured in our experiments. VSMCs attach to the extracellular matrix via integrins and connect to neighbouring cells via cadherins (39). These two adhesion molecules are sensitive to mechanical forces and play a key mechanosensing role, mediating cellular response to (changes in) mechanical loading (40). Notably, because integrins are cell surface proteins, they are not directly connected to the actin cytoskeleton, which is mediated by focal adhesions (FAs). FAs are mechanosensitive complexes, consisting of structural, signalling, and actin cross-linking proteins (41). Whereas FA’s structural module connects ECM binding proteins to the cell’s contractile filaments, the signalling module is involved in VSMC contraction via interaction with L-type calcium channels (LTCC) (42, 43). Importantly, external loads, such as the axial stretch, influence FA stability and growth (44). For example, in conditions of high-frequency cyclic stretch, FAs reorganize perpendicularly to the direction of the stretch (45). Therefore, different loading conditions are likely to affect how FAs are distributed and oriented within the cell and may affect their interaction with LTCC (46). Although changes in FA dynamics under different loading conditions could alter the artery’s mechanical properties, this effect cannot be captured by our computational models. Because our simulations closely matched the experimental data, the observed differences in contractile behaviours are more likely explained by the differential loading of ECM constituents with the two setups.

### Implications for experimental design in vascular research

This work, together with our previous head-to-head comparison study between the ROTSAC and DynamX setups (1), underscores the pivotal role that experimental methods play in preclinical vascular research. We illustrated how the mechanical properties of the same biological tissue may differ when interrogated using different techniques. For example, ROTSAC identified age differences in the biomechanics of the mouse thoracic aorta (**Figure 2C** and (1)), which, however, were irrelevant for *in vivo*-like loading conditions (DynamX, **Figure 2D**). This incongruencies do not make one experimental method inherently superior to the other but require researchers to carefully consider their experimental choices in relation to their research questions and, in light of these, evaluate the generalisability of their findings. As shown herein, constitutive modelling is a powerful tool for performing such evaluations. However, the necessity of extensive biomechanical data for accurate parametrisation limits its general applicability (e.g., cbQLV model parameterisation on ROTSAC data would lead to inaccurate simulation of DynamX-like loading conditions). Nonetheless, as we argued in our head-to-head comparison study (1), a critical appraisal of differences between experimental conditions may be sufficient in many applications.

### Modelling considerations

The mouse-specific parameterisation of our cbQLV was based solely on the DynamX biaxial biomechanical data, i.e., the ROTSAC experimental data had no impact on the determination of the model parameters. It should be noted that simulating ROTSAC-like loading conditions through a DynamX data-driven arterial model implies a considerable degree of extrapolation, i.e., the ROTSAC deformation field falls well outside the range of deformations explored with DynamX. Indeed, with DynamX, arteries were tested predominantly under biaxial extension, whilst the ROTSAC leads to axial compression (Supplementary material, **Figure S2**). Despite the considerable extrapolation of highly non-linear biomechanical responses, our simulations of ROTSAC-like loading showed a remarkable level of agreement with the corresponding experimental measurements (**Figure 2**), except only for the diameter difference between aged and adult mice (**Figure 2A**). These findings suggest that our model not only captured well the mechanical response of the mouse aorta but also effectively recapitulated how whole-artery biomechanics arises from the individual contributions of mechanically relevant wall constituents (elastin, collagen and VSMCs). Nonetheless, we acknowledge that we did not perform any experimental validation of our modelling-derived microstructural insights and that our model inherently simplifies the complex micromechanics of the arterial wall tissue. Directly measuring these individual constituent contributions experimentally remains difficult. As such, our approach should be considered as a useful tool to achieve a plausible, biomechanics-informed interpretation of the link between whole organ function and the underlaying arterial microstructure.

## Conclusions

The present work illustrates how the different loading conditions imposed by different mechanical testing techniques for arteries may result in differential loading of specific microstructural constituents within the arterial wall. This, in turns, affects the measured biomechanical responses and may lead to incongruencies between experimental observations obtained with different setups, even when investigating the same experimental groups (e.g., adult vs aged mice here) and biological processes (e.g., VSMC contraction). Therefore, it is important to select an experimental setup that applies loading conditions suited to the study’s research question and, ideally, closely reflects those experienced by the vessel *in vivo*.

## Appendix

Given Eq. 5, Eq. 6 yields the following relationships for the VSMC 2^nd^ PK stresses

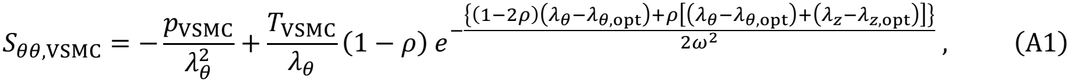

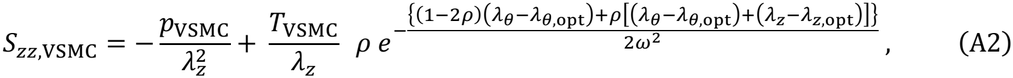

and 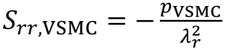.

## Acknowledgements

None.

