## Supplementary material for "Computational modelling reveals differential engagement of arterial wall constituents between different *ex vivo* biomechanical testing setups"

### Differential engagement of arterial wall constituents explains incongruencies between experimental observations with different mechanical testing setups

An experimental data-driven computational modelling study


Alessandro Giudici,[1,2,]* Cédric H.G. Neutel,[1,3] Koen W.F. van der Laan,[1]
Callan D. Wesley,[3] Margarita G. Pencheva,[1,4] Casper G. Schalkwijk,[4]
Tammo Delhaas,[1] Pieter-Jan Guns,[3,#] Koen D. Reesink,[1,#] Bart Spronck[1,5,#]

* Corresponding author
[#] Authors contributed equally


#### Supplementary material

### Supplementary figures

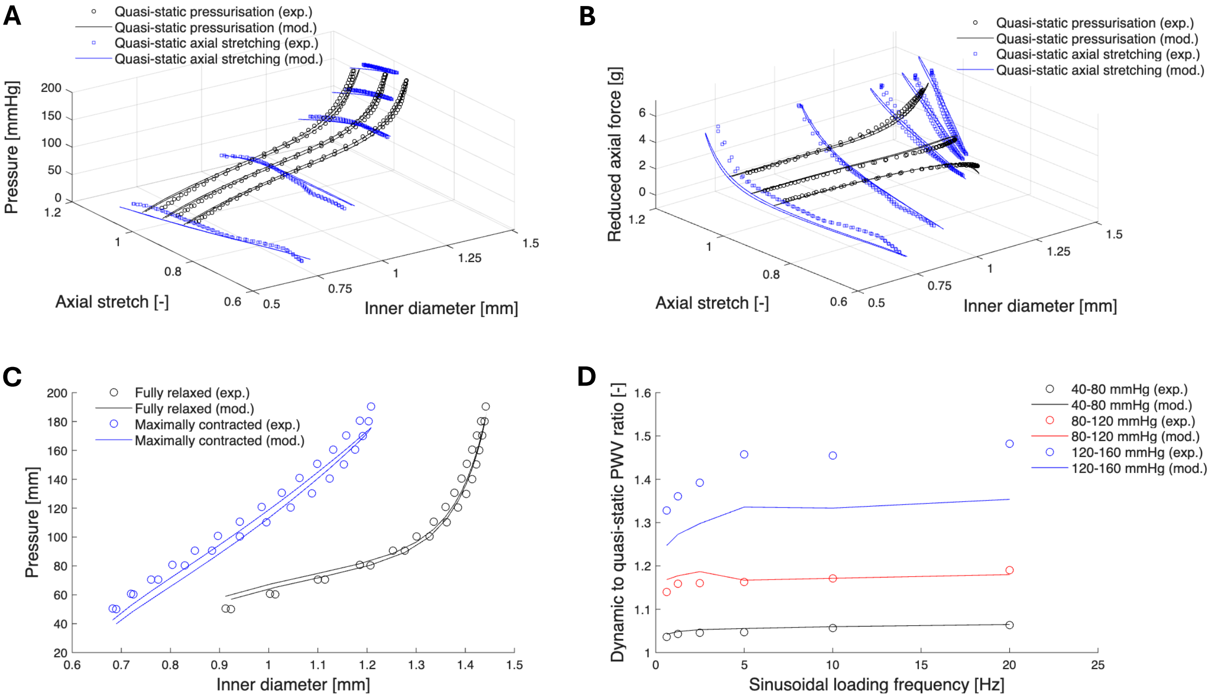


**Figure S1** – Example of fitting of the comprehensive DynamX experimental data with our constituent-based quasi-linear viscoelastic model. DynamX is a physiologically relevant biaxial testing setup that subjects arteries to simultaneous controlled (dynamic) pressurisation and stretching along the main axis while measuring the resulting diameter distension and axial force. Our comprehensive biomechanical characterisation protocol involves three main steps: 1) quasi-static characterisation of the passive biomechanics of the tissue (i.e., with fully relaxed vascular smooth muscle cells, VSMC), 2) quasi-static characterisation of the active biomechanics of the tissue (comparing full VSMC relaxation with maximal contraction), and 3) characterisation of arterial viscoelasticity *via* dynamic pressurisation experiments. **Panels A** and **B** depict the model capture of the passive biomechanics testing protocol, consisting of three quasi-static pressurisation tests at different constant levels of axial stretch and five quasi-static axial stretching tests at different constant transmural pressures. **Panel C** shows the model fit of the active biomechanics testing protocol, which compares the artery’s quasi-static pressurisation in the maximally contracted and fully relaxed VSMC states. **Panel D** illustrates the ability of the model to capture the pressure-dependent viscoelastic stiffening of arteries, expressed as an increase in pulse wave velocity (PWV) between quasi-static and dynamic (sinusoidal) pressurisation conditions over three distinct pressure ranges. A detailed description of the mechanical testing protocol and parameter estimation method can be found in our previous publications (1, 2).

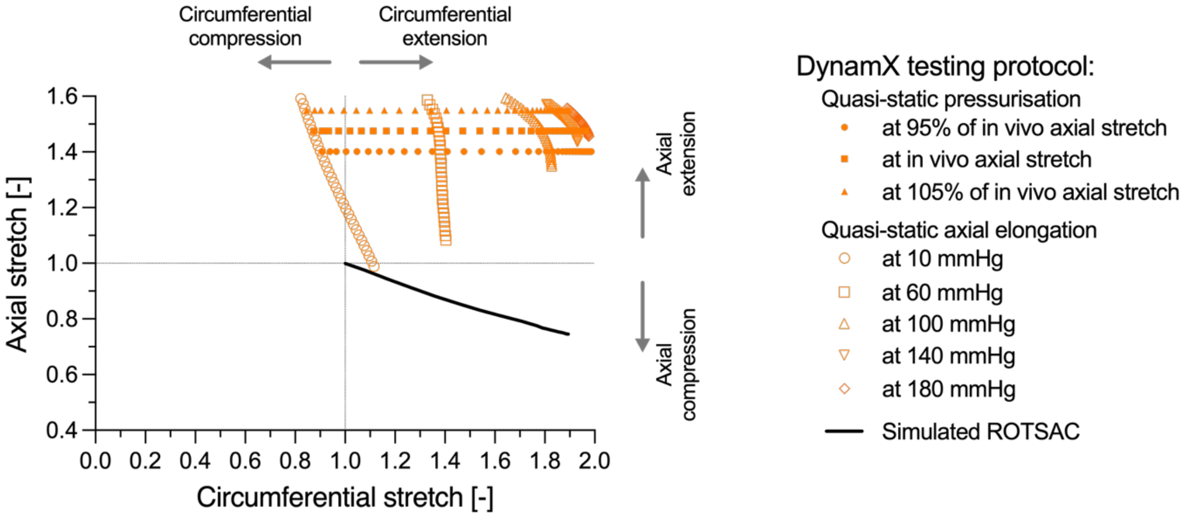



**Figure S2** – Comparison between the “explored” arterial biaxial deformation space with the DynamX testing protocol and the simulated deformation under ROTSAC-like loading conditions. With DynamX, arteries are predominantly tested under physiological tensile loading in both circumferential and axial directions. Conversely, arteries are subjected to circumferential extension and axial compression with the ROTSAC.

### Supplementary tables

**Table S1** – Parameters of the DynamX-based constituent-based quasi-linear viscoelastic model used to capture the behaviour of the n=10 murine thoracic descending aortas tested in this study.

| | | Adult mice | | | | | Old mice | | | | |
|---|---|---|---|---|---|---|---|---|---|---|---|
| | Parameter | A1 | A2 | A3 | A4 | A5 | O1 | O2 | O3 | O4 | O5 |
| Geometry | $D_{\mathrm{i}}$ [mm] | 1.35 | 1.48 | 1.37 | 1.28 | 1.38 | 1.30 | 1.41 | 1.36 | 1.29 | 1.24 |
| | $H$ [μm] | 42.6 | 49.9 | 54.4 | 60.4 | 53.1 | 78.1 | 79.4 | 83.6 | 63.2 | 73.5 |
| Elastin | $\mu$ [kPa] | 31.9 | 27.6 | 30.5 | 25.0 | 25.0 | 17.3 | 18.9 | 18.4 | 28.0 | 18.2 |
| | $\lambda_{\theta,\mathrm{e}}$ [-] | 1.94 | 2.00 | 1.84 | 2.03 | 2.09 | 1.87 | 1.91 | 1.85 | 1.82 | 1.79 |
| | $\lambda_{z,\mathrm{e}}$ [-] | 1.54 | 1.59 | 1.47 | 1.56 | 1.69 | 1.39 | 1.45 | 1.47 | 1.56 | 1.45 |
| | $\nu_{\mathrm{e}}$ [-] | 0.002 | 0.000 | 0.002 | 0.042 | 0.015 | 0.048 | 0.000 | 0.000 | 0.000 | 0.001 |
| | $\tau_{2,\mathrm{e}}$ [s] | 100.0 | 99.7 | 100.0 | 100.0 | 100.0 | 100.0 | 100.0 | 100.0 | 100.0 | 100.0 |
| Collagen | $k_1^{1-4}$ [kPa] | 65.3 | 68.2 | 47.7 | 26.9 | 53.0 | 0.9 | 38.9 | 35.8 | 89.0 | 28.5 |
| | $k_2^1$ [-] | 4.33 | 4.23 | 4.70 | 2.66 | 3.68 | 0.22 | 5.92 | 6.38 | 13.27 | 4.08 |
| | $k_2^2$ [-] | 4.46 | 4.71 | 5.08 | 3.09 | 3.95 | 0.38 | 4.50 | 6.25 | 6.67 | 4.96 |
| | $k_2^{3,4}$ [-] | 11.54 | 16.31 | 12.47 | 7.32 | 11.17 | 0.48 | 14.50 | 13.98 | 44.52 | 10.36 |
| | $\alpha^{3,4}$ [rad] | 0.64 | 0.65 | 0.67 | 0.70 | 0.66 | 0.59 | 0.68 | 0.65 | 0.59 | 0.71 |
| | $\lambda_{\mathrm{c}}$ [-] | 1.15 | 1.12 | 1.15 | 1.21 | 1.15 | 1.80 | 1.13 | 1.14 | 1.07 | 1.17 |
| | $\nu_{\mathrm{c}}$ [-] | 0.061 | 0.065 | 0.078 | 0.059 | 0.041 | 0.026 | 0.048 | 0.054 | 0.052 | 0.075 |
| | $\tau_{2,\mathrm{c}}$ [s] | 22.5 | 21.9 | 20.9 | 11.7 | 44.0 | 31.5 | 28.2 | 19.5 | 13.3 | 18.7 |
| Vascular smooth muscle cell | $T_{\mathrm{VSMC}}$ [kPa] | 558.5 | 721.3 | 690.5 | 374.5 | 397.9 | 128.3 | 152.2 | 305.2 | 88.3 | 305.5 |
| | $\omega$ [-] | 0.25 | 0.28 | 0.27 | 0.37 | 0.33 | 0.41 | 0.41 | 0.38 | 0.21 | 0.27 |
| | $\rho$ [-] | 0.15 | 0.15 | 0.18 | 0.14 | 0.08 | 0.02 | 0.05 | 0.04 | 0.07 | 0.11 |
| | $\lambda_{\theta,\mathrm{opt}}$ [-] | 1.19 | 1.17 | 1.15 | 1.16 | 1.03 | 1.18 | 1.19 | 1.07 | 0.97 | 1.19 |
| | $\lambda_{z,\mathrm{opt}}$ [-] | 1.02 | 1.02 | 1.02 | 1.00 | 1.03 | 1.05 | 1.01 | 1.01 | 1.01 | 1.03 |
| | $\nu_{\mathrm{VSMC}}$ [-] | 0.050 | 0.092 | 0.079 | 0.074 | 0.049 | 0.008 | 0.200 | 0.200 | 0.000 | 0.059 |
| | $\tau_{2,\mathrm{VSMC}}$ [s] | 120.8 | 64.2 | 45.6 | 37.3 | 1000.0 | 67.7 | 36.5 | 47.6 | 10.0 | 104.1 |

$D_{\mathrm{i}}$: inner diameter of the vessel in the *in vivo* reference configuration, $h$: wall thickness in the *in vivo* reference configuration, $\mu$: elastin stiffness-like parameter, $\lambda_{\theta,\mathrm{e}}$: elastin circumferential deposition stretch, $\lambda_{z,\mathrm{e}}$: elastin axial deposition stretch, $\nu_{\mathrm{e}}$: elastin viscous gain parameter, $\tau_{2,\mathrm{e}}$: upper viscoelastic relaxation time constant of elastin, $k_1^{1-4}$: collagen fibre stiffness-like parameter, $k_2^1$: collagen non-linearity parameter of the axially oriented fibre family, $k_2^2$: collagen non-linearity parameter of the circumferentially oriented fibre family, $k_2^{3,4}$: collagen non-linearity parameter of the diagonally oriented fibre families, $\alpha^{3,4}$: diagonal collagen fibre orientation angle, $\lambda_{\mathrm{c}}$: collagen deposition stretch in the fibre direction, $\nu_{\mathrm{c}}$: collagen viscous gain parameter, $\tau_{2,\mathrm{c}}$: upper viscoelastic relaxation time constant of collagen fibres, $T_{\mathrm{VSMC}}$: stiffness-like parameter for peak stress generated by vascular smooth muscle cells (VSMC), $\rho$: dispersion parameter for in-plane anisotropy of VSMC contribution, $\omega$: standard deviation of VSMC gaussian stress function, $\lambda_{\theta,\mathrm{opt}}$: optimal circumferential stretch for maximum VSMC force production, $\lambda_{z,\mathrm{opt}}$: optimal axial stretch for maximum VSMC force production, $\nu_{\mathrm{VSMC}}$: VSMC viscous gain parameter, $\tau_{2,\mathrm{VSMC}}$: upper viscoelastic relaxation time constant of VSMC.
